# Microtubule Associated Protein Tau Regulation of PI3K/Akt Survival Signaling in Neurons

**DOI:** 10.64898/2026.12.28.777177

**Authors:** Narendra Thapa, Mo Chen, Tianmu Wen, Molly Lettman, Poorwa Awasthi, Vincent L. Cryns, Anjon Audhya, Richard A. Anderson

**Author notes:** **Correspondence:** Narendra Thapa, PhD;, Richard A Anderson, PhD.

## Abstract

Neuronal cell survival is critical for delaying or postponing the development of neurodegenerative diseases, including Alzheimer’s and Parkinson diseases. Yet, the understanding of mechanism of how tauopathies are associated with progressive loss of functional and surviving neurons in brain remains unclear. We have shown that the non-neuronal microtubule-associated protein 4 (MAP4) binds and regulates the class Iα PI 3-kinase (PI3Kα) a major PI 3-kinase responsible for activating the PI3K/Akt survival signaling in response to activated tyrosine receptor kinases. The neuronal microtubule binding protein Tau is homologous to MAP4 in the PI 3-kinase binding regions, and here we reveal that tau interacts with PI3Kα. Tau and PI3Kα are spatially localized at the microtubule tract of mouse primary hippocampus and iPSC-derived human neurons. Tau association with PI3Kα drives PI3,4,5P_3_ lipid messenger generation and activation of Akt at the proximity of microtubules in axons and dendrites. Microtubule disruption or the loss of tau affects insulin-stimulated Akt activation. This study unveils the possible mechanism on how tauopathies affect PI3K/Akt survival signaling pathway leading to loss of functional and surviving neurons during the development of neurodegenerative diseases.

**In brief:** The class Iα PI 3-kinase associates with tau and regulates agonist activation of Akt

## INTRODUCTION

Neurons are largely non-proliferative(1) as such neurodegenerative diseases, such as Alzheimer’s disease and Parkinson’s disease result from progressive loss of neuronal cell populations in the adult brain(2). Therefore, the survival of neurons is essential for blocking the development of neurodegenerative diseases(3, 4). Neurotrophic growth factors including brain-derived neurotrophic factor (BDNF), nerve growth factor (NGF), glial-cell derived neurotrophic factor (GDNF) and ciliary neurotrophic factor (CNTF) promote the survival, growth and differentiation of neurons(4–7). Many of these neurotrophic growth factors function through tyrosine receptor kinases (Trks) activating phosphatidylinositol 3-kinase (PI3K)/Akt signaling and other signaling pathways(4, 5). Similarly, growth factors like insulin, insulin-like growth factors (IGF), platelet-derived growth factor (PDGF), fibroblast growth factor (FGF) and vascular endothelial growth factor (VEGF), all have neurotrophic effects and activate the receptor tyrosine kinases (RTKs) to drive PI3K/Akt signaling(4, 8, 9). Activated PI3K/Akt signaling and its downstream target molecules such as Akt, GSK3α/β, mTOR, FOXO transcription factors, and TSC complexes are all critical players of neuronal cell growth and survival(10–18).

Neurons are terminally differentiated cells consisting of dendrites at cell body and axons(19). The axons are composed of an array of microtubules essentially equipping neurons to convey rapid trafficking of intracellular vesicles(19). As intracellular signaling pathways, such as PI3K/Akt is closely associated with intracellular vesicle trafficking of cell surface receptors to and from plasma membrane, microtubule serves as a conveyer of the intracellular signaling pathway(20–22). Tau, a neuron-specific microtubule-associated protein decorating microtubules plays a critical role in stabilizing microtubule and guiding a long-distance axonal transport for efficient neurotransmission and bidirectional endosomal vesicles trafficking coupled with intracellular signaling pathways(9, 19, 23, 24). The expression level and phosphorylation of tau play a critical roles in the pathophysiology of neurons and most neurodegenerative diseases, and these are termed tauopathies(25).

Previously, we discovered phosphatidylinositol 3-kinase alpha (PI3Kα) enzyme, a major PI 3-kinase enzyme responsible for activating the PI3K/Akt signaling downstream of activated receptor tyrosine kinases is distributed along the microtubule via an interaction with microtubule-associated protein 4 (MAP4)(26–28). MAP4 contains four microtubule-binding domains (MTBD), and these domains individually bind C2 domain of p110α, a catalytic subunit of PI3Kα(28, 29). The microtubule-binding domains of tau and MAP4 display a high level of homology, suggesting that tau may also bind PI3Kα and regulate PI3K/Akt signaling in neurons.

Here, we demonstrate a direct tau interaction with the PI3Kα holoenzyme and with the purified C2 domain of p110α. This mirrors the interaction of PI3Kα with MAP4. The Tau association with PI3Kα increases in response to agonist stimulation. PI3,4,5P_3_ lipid messenger and activated Akt co-localizes with tau in primary hippocampal neurons. Further, the silencing of Tau diminished agonist activation of Akt. The combined data indicate that tau binds and regulates the PI3Kα/Akt signaling similar to MAP4.

## RESULTS

### Tau interacts with PI3Kα

The adult human brain expresses six variants of tau with or without N-terminal projection domain (N) and 3 or 4 microtubule-binding domains (MTBD)(30). The domain structure of the longest isoform of tau with N-terminal projection, proline-rich regions, four consecutive microtubule-binding domains (**MTBD**) followed by C-terminal tail is shown in schematic diagram (**Figure 1A**). MAP4 interacts with PI3Kα via its MTBD interacting with C2 domain of p110α(28). The MTBD of tau and MAP4 display high level of homology, and their comparison is shown in **Figure 1B** suggesting that tau, similar to MAP4, may well regulate PI3K/Akt survival signaling in neurons. The major PI 3-kinase enzyme responsible for activating the PI3K/Akt signaling downstream of activated receptor tyrosine kinases is PI3Kα. The PI3Kα is a heterodimer of p85 adaptor and p110α catalytic subunit and C2 domain is a well-known membrane interacting domain present in p110α catalytic subunit (**Figure 1C**). A microscale thermophoresis (MST) assay was performed using *E. Coli* expressed and purified tau protein with PI3Kα holoenzyme expressed and purified from yeast showed interaction with a high affinity (**Figure 1D**). Previously, C2 domains in p110α were identified as a MAP4-binding domain(28). Consistently, tau also interacted with C2 domain as shown using the MST assay (**Figure 1E**), indicating that tau interacts with PI3Kα via its C2 domain as with MAP4.

**Figure 1:**
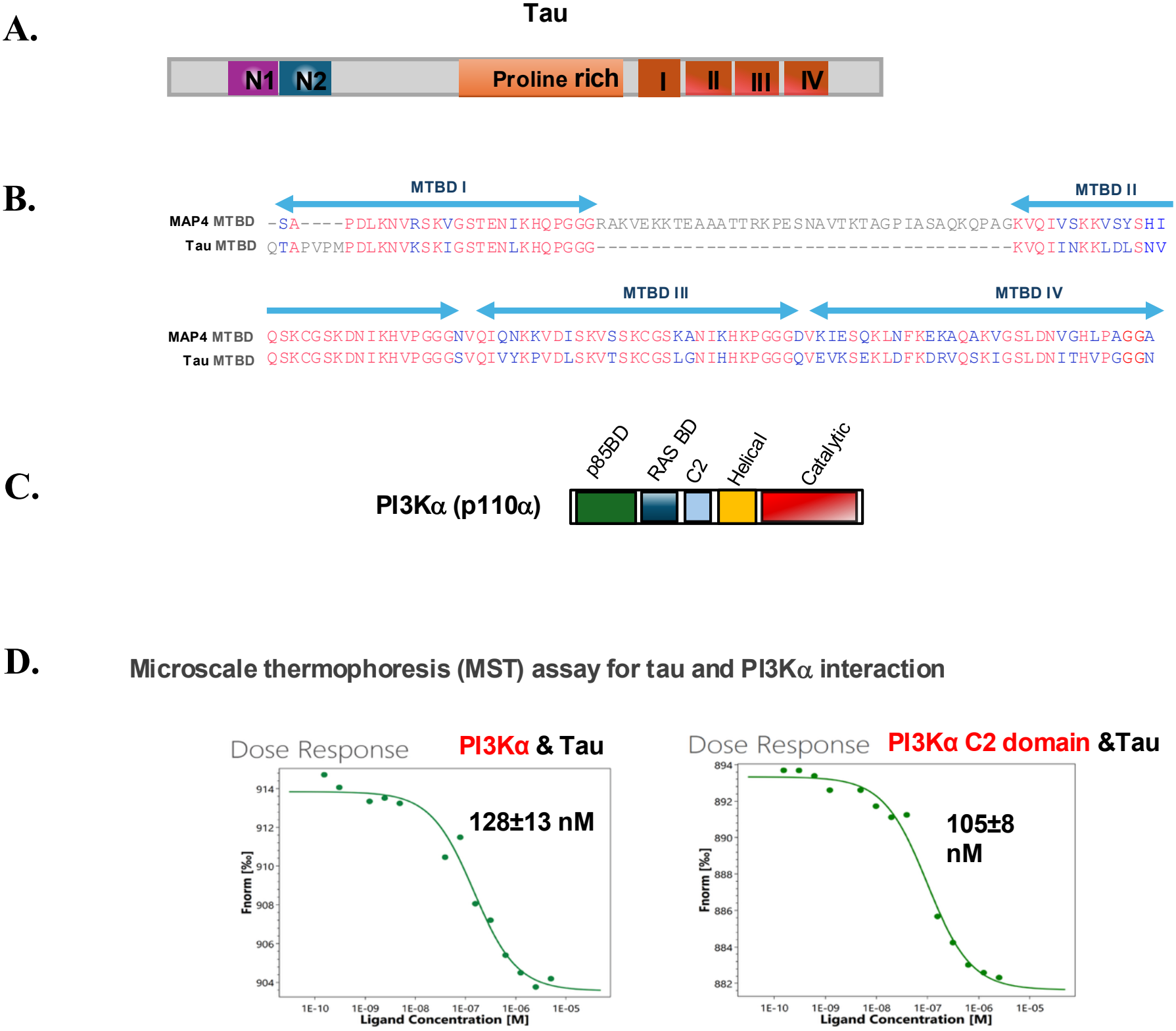
Tau interacts with PI3Kα. **A**, Schematic diagram of tau illustrating its different domains. There are six different splice variants of tau with varying numbers of microtubule-binding domains (MTBDs). **B,** Comparison of the microtubule-binding domains of tau and MAP4. **C,** Schematic diagram of PI3Kα catalytic subunit p110α. **D**, Microscale thermophoresis (MST) demonstrating tau interaction with PI3Kα. The purified tau protein expressed and purified from bacteria were used to bind with either PI3Kα holoenzyme (expressed and purified from yeast) or C2 domain of the p110α catalytic subunit expressed and purified from bacteria.

### Tau associates with PI3Kα and its downstream target molecules

We analyzed tau association with PI3Kα and its downstream target molecules by co-immunoprecipitation (IP) assay using lysates prepared from rat brain tissue. The interaction between Tau and PI3Kα occurs in the brain as shown by an interaction of tau with PI3Kα by co-immunoprecipitation (IP) when tau is IP’ed from rat brain or PC12 cells (**Fig. 2A-B**). The IP of tau from rat brain also demonstrated that mTOR as indicated by co-IP with raptor and HSP110 (**Fig. 2A**). Raptor is a subunit specific to the mTORC1 complex(31). HSPH1 or HSP110, a heat shock protein, which functions in protein folding was also co-immunoprecipitated with tau from rat brain lysates. Further, the co-IP of PI3Kα with tau is stimulated by insulin **(Fig. 2B**). The data suggests that tau and PI3Kα associate like that of MAP4 and PI3Kα (28, 32) and the was further explored in neurons.

**Figure 2:**
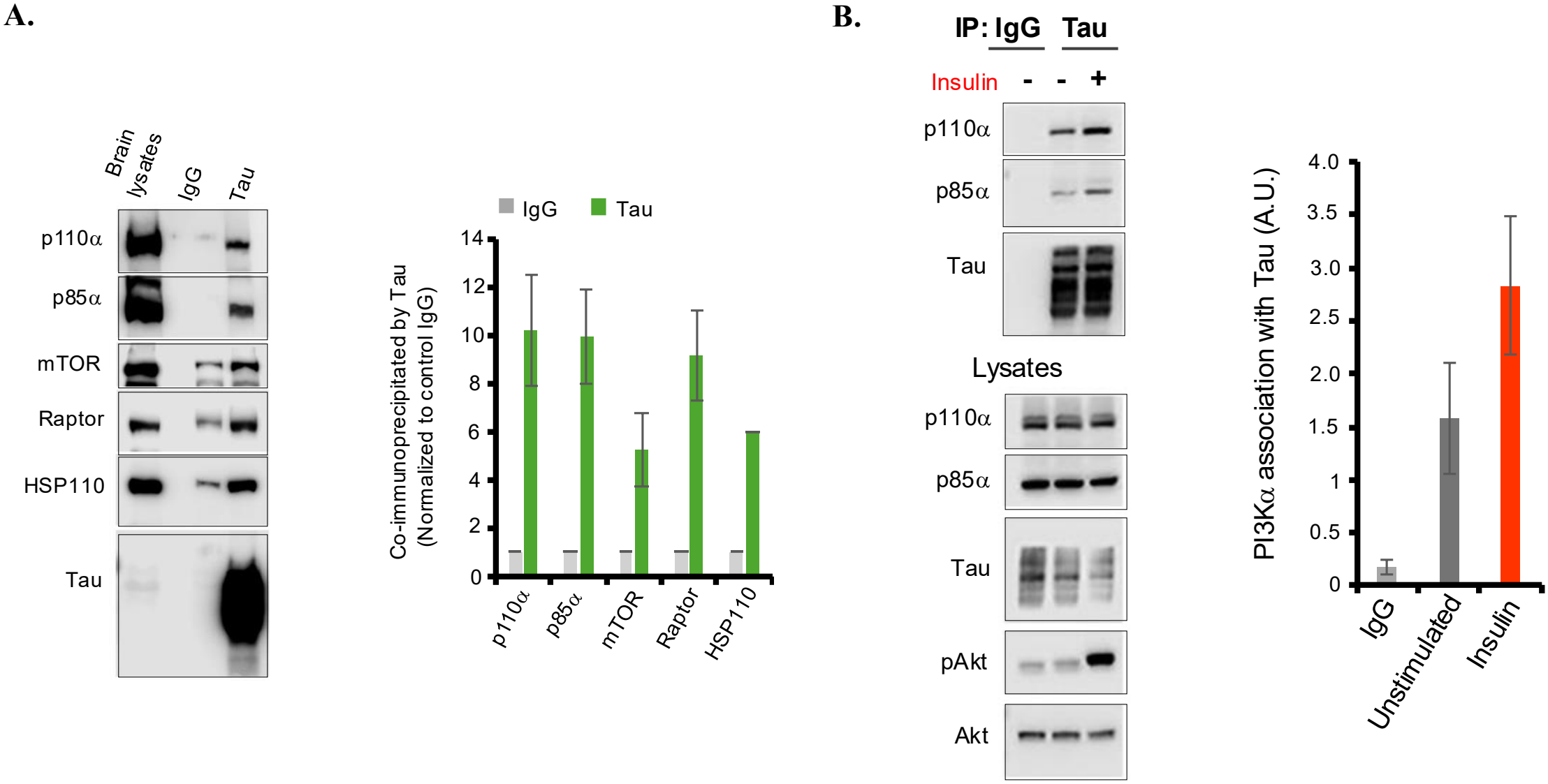
Tau associates with PI3Kα and PI3K/Akt pathway components. **A,** Tau co-immunoprecipitates PI3Kα. The lysates prepared from whole rat brain were used to immunoprecipitate tau and co-immunoprecipitation of PI3Kα (p110α catalytic subunit and p85α adaptor subunits), mTOR, raptor and HSP10 were examined by western blotting using specific antibodies. **B,** Increased tau association with PI3Kα in response to insulin stimulation. PC12 cells either serum-starved or stimulated with insulin (100 ng/ml) for 5 minutes before harvesting the cells. Tau was immunoprecipitated and co-immunoprecipitated PI3Kα were examined by western blotting.

### Tau and PI3Kα co-localize along axons

As tau and PI3Kα interact directly by MST and by co-IP, we determined if there was an interaction in neurons. The tau and PI3Kα interaction was detected by a proximity ligation assay and this complex was localized along the microtubules in primary mouse hippocampal neurons (**Fig. 3A**). Further, human iPSC-derived neurons were stimulated or not with insulin for 5 minutes before fixing the cells and analyzing for a tau and PI3Kα interaction using a PLA assay (**Fig. 3B**). The results demonstrated that the tau and PI3Kα interaction was increased by insulin stimulation (**Fig. 3B-C**).

**Figure 3:**
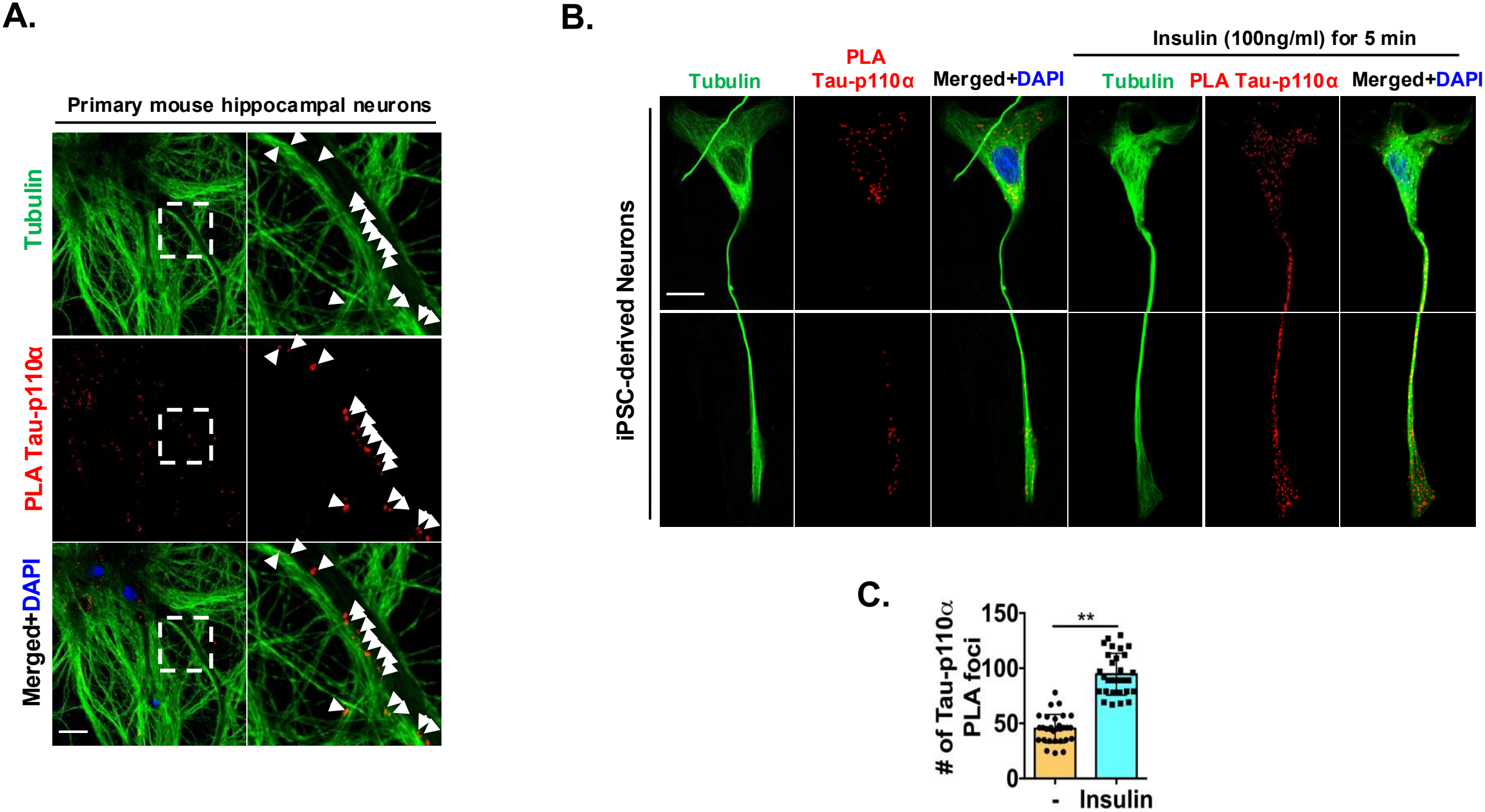
Proximity ligation assay (PLA) depicting tau and PI3Kα association along microtubules. **A,** Mouse hippocampus neurons were used to demonstrate tau association with PI3Kα by PLA using specific antibodies as described in “**Materials and Methods**”. **B,** Human iPSC-derived neurons were stimulated with insulin for 5 minutes before fixing the cells for the PLA using specific antibodies to tau and PI3Kα.

Our and other studies show PI3Kα localization along the microtubule in various types of cell types(28, 33, 34). MAP4 interaction facilitates PI3Kα distribution along the microtubule(28). To define the similar role of tau in scaffolding the PI3Kα along the microtubule in neurons, the proximity ligation assay (**PLA**) was used to detect tau and PI3Kα interaction as well as their spatial localization inside the cells. The PLA detect proteins in proximity of less than >40 nm(35). Consistent with an interaction, the PLA signal between tau and PI3Kα were distributed along microtubules of primary rat neurons and iPSC-derived neurons (**Figure 3A-B**). Furthermore, this association was stimulated by insulin (**Figure 3B**) consistent with the stimulation observed in PC12 cells (**Figure 2B**). This shows that tau and PI3Kα complex is distributed along the microtubules in axons and tau may recruit PI3Kα along the microtubule to regulate PI3K/Akt signaling in synergy with MAP4 regulation of PI3K/Akt signaling in non-neuronal cells(28). The tau and PI3Kα association by PLA was also observed in rat pheochromocytoma cell line, PC12 cells and was stimulated by insulin (**Figure 5C**).

Next, we used rat pheochromocytoma PC12 cells to investigate tau association with PI3Kα in response to insulin stimulation using immunoprecipitation. As shown in **Figure 3B**, the stimulation of PC12 cells with insulin resulted in Akt activation and increased tau association with PI3Kα with both the PI3Kα catalytic p110 and p85 regulatory subunits. This indicates that the tau association with PI3Kα is regulated by growth factor stimulation.

### Activated Akt and the PI3,4,5P_3_ lipid messenger co-localizes with tau along microtubules

In classical PI3K/Akt signaling pathway, PI3,4,5P_3_ lipid messenger generation and Akt activation is thought to be largely localized to the plasma membrane(36). However, we demonstrated agonist-stimulated PI3, 4,5P_3_ lipid messenger generation and Akt activation on endosomal compartments that are along microtubules(28). This was consistent with reports showing constitutive engagement of Akt with the PI3,4,5P_3_ lipid messenger is required for its activation, and indicates a spatial localization of PI3K/Akt signaling at compartments separate from the plasma membrane(37). The immunofluorescence was performed with antibodies specific for PI3,4,5P_3_ and activated Akt using anti-phospho-Akt as before (28, 38, 39) in primary rat hippocampus neurons. The PI3,4,5P_3_ lipid messenger co-localized with tau along microtubule tracts in human primary cortical neurons (**Figure 4A**). Activated phospho-Akt was also distributed along microtubules and co-localized with tau (**Figure 4B**).

**Figure 4:**
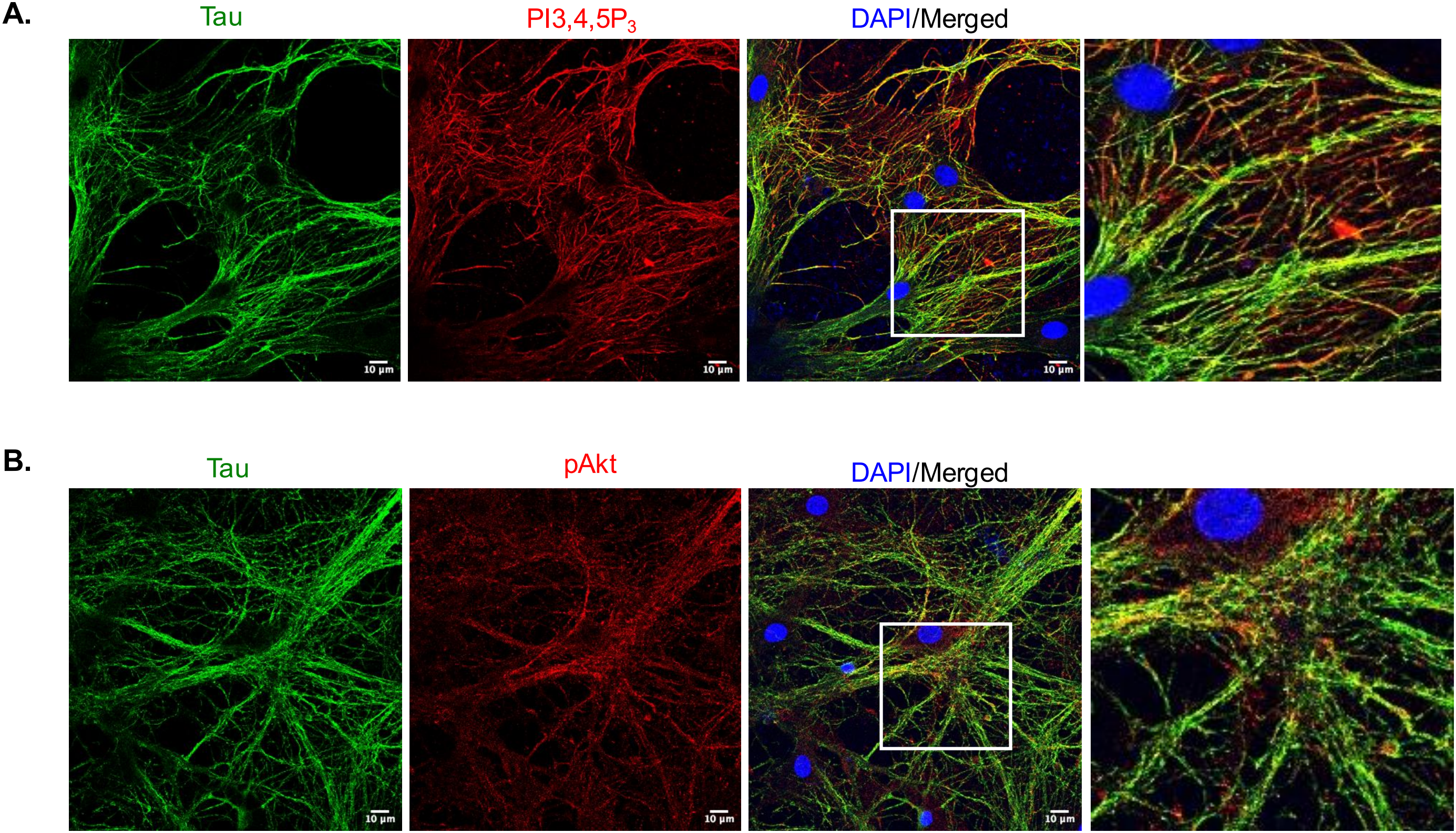
Co-localization of tau with PI3,4,5P_3_ lipid messenger and activated Akt. The primary rat hippocampus neurons were cultured for 2-3 weeks in neurobasal mediums to allow their proper attachments, spreading and growth. Then, neurons were fixed for immunofluorescence microscopy using specific antibodies for tau and PI3,4,5P_3_ (**A**) or activated Akt (**B**).

As tau, PI3,4,5P_3_, PI3Kα, and activated Akt all are aligned with microtubules, we explored if the disassembly of microtubules or loss of tau may impair PI3K/Akt signaling. Consistently, insulin-stimulated Akt activation was compromised in rat pheochromocytoma PC12 cells treated with microtubule depolymerizing agent vincristine (**Figure 5A).** Also, tau knockdown impaired insulin stimulated Akt activation (**Figure 5B**). This aligns well with the regulated interaction between tau and PI3Kα by co-immunoprecipitation (**Figure 3B**) and PLA assay (**Figure 5C)** indicating that the tau interaction with PI3Kα provides a platform for PI3K/Akt activation and signaling in neurons.

**Figure 5:**
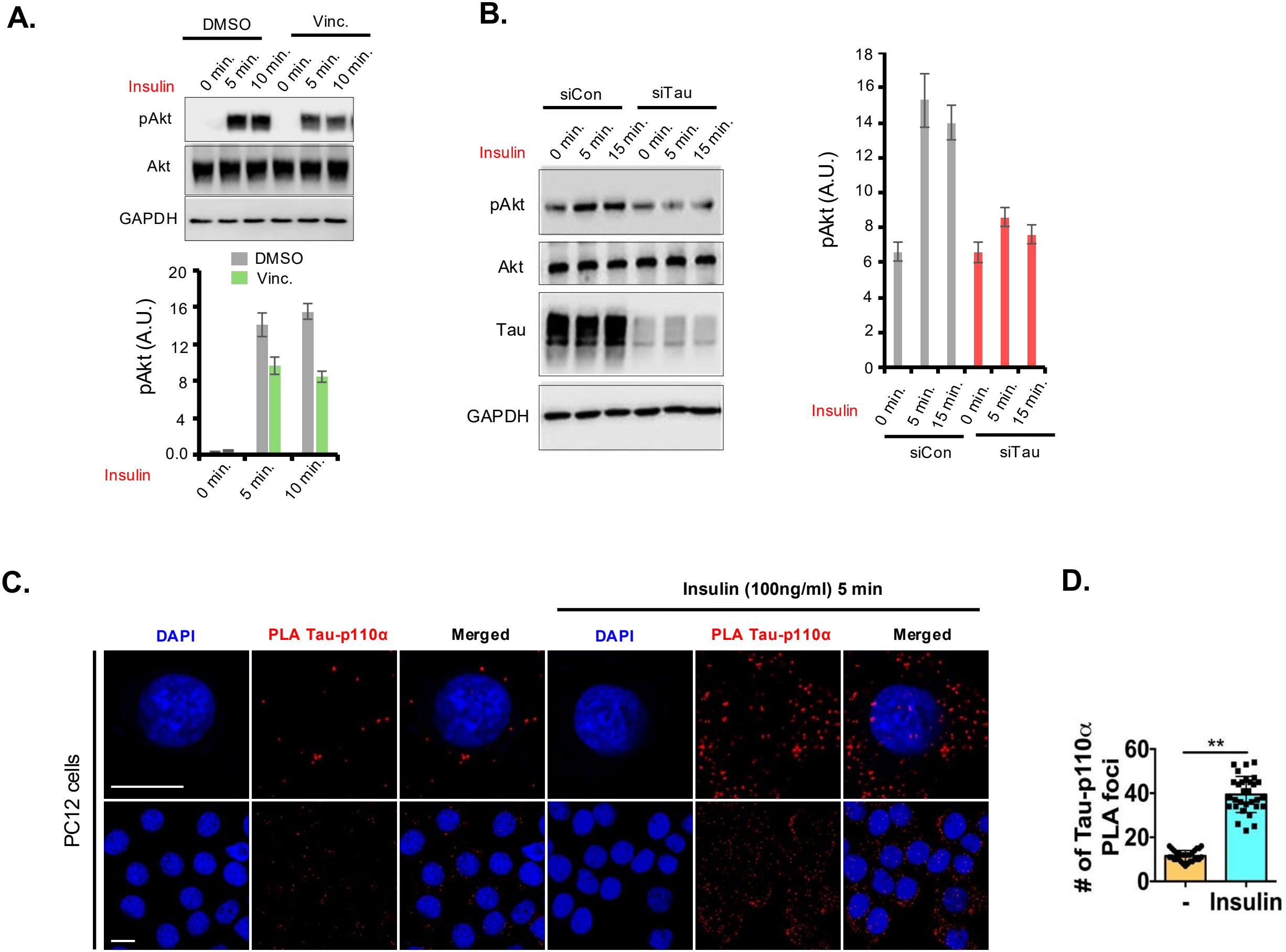
Microtubule depolymerization and tau knockdown affects insulin-stimulated Akt activation. **A,** PC12 cells were treated with vincristine (5 nMol.) for 30 minutes before insulin-stimulation for 5 minutes. The activated Akt was examined by western blotting. **B,** the siRNA specific to rat tau was used to knockdown tau in PC12 cells. 48-hours after siRNA-transfection, cells were starved overnight before insulin stimulation followed by examination of activated Akt by western blotting. **C,** Proximity ligation assay depicting increase tau association with PI3Kα in response to insulin stimulation.

## DISCUSSION

Neurodegenerative diseases, including Alzheimer’s disease and Parkinson’s disease are associated with progressive loss of functional neurons(40). As tauopathies including Alzheimer’s disease are the most prevalent and complex neurodegenerative diseases of aging(41) yet the underlying mechanisms for tauopathies are not fully defined with few approved drug for treatment(42). As neurons are largely non-proliferative in adults preserving functional and surviving neurons is key to impede the development of neurodegenerative diseases(3). PI3K/Akt signaling, a major pro-survival signaling pathway is driven by different neurotropic growth factors in brain(4) and studies show the beneficial effect of neurotropic growth factors supplements for the neurodegenerative diseases(5).

In pathogenesis of tauopathies and Alzheimer’s disease the hyperphosphorylation of tau and the loss of hyperphosphorylated tau binding to microtubules and its aggregation to form neurofibrillary tangles that leads to neuronal dysfunction, synaptic impairment, and pathogenesis of neurodegenerative diseases(30). Tau is phosphorylated at many serine/threonine residues by multiple kinases including glycogen synthase kinase-3α/β (**GSK3α/β**)(30). Serine-262 and serine-356 are phosphorylated in the first MTBD and fourth MTBD of tau by GSK3α/β play key, early initiating roles in Alzheimer’s disease (43–45). Activated PI3K/Akt signaling is required for inhibition of GSK3α/β, which was first identified as a substrate of activated Akt and Akt phosphorylates serine-9/21 of GSK3α/β inhibiting its activity (46–48). Tau interaction with PI3Kα and spatial activation of PI3K/Akt signaling along microtubule and axonal endosomes is positioned to be a mechanism for regulating GSK3α/β phosphorylation of tau and thus maintaining tau’s binding to microtubules. An inability of hyperphosphorylated tau to support PI3K/Akt signaling may result in increased GSK3α/β activity that enhances tau hyperphosphorylation, tau aggregation and impaired PI3K/Akt survival signaling in negative feedback manner(49–51). As hyperphosphorylation of tau is an early event(30), understanding how tau hyperphosphorylation by GSK3α/β or other kinases disengages tau from a functional PI3Kα interaction impairing spatial PI3K/Akt signaling along microtubule will be important to define. Other studies have shown a connection between tau and PI3K signaling(1, 8, 9, 13, 41, 52–56) that are consistent with this work that demonstrates and association of PI3Kα with tau and the spatial localization of PI3Kα, PI3,4,5P_3_ lipid messenger generation and activated Akt at microtubules in neurons (see **Figures 3-4**). Our study provides an important clue about understanding the role of tau in PI3K/Akt survival signaling and consequences of tauopathies on survival of neurons (**Figure 6**). It is also important to note that tau is expressed in cancers and could be a mechanism to regulate PI3K/Akt in these pathologies as well (57, 58).

**Figure 6:**
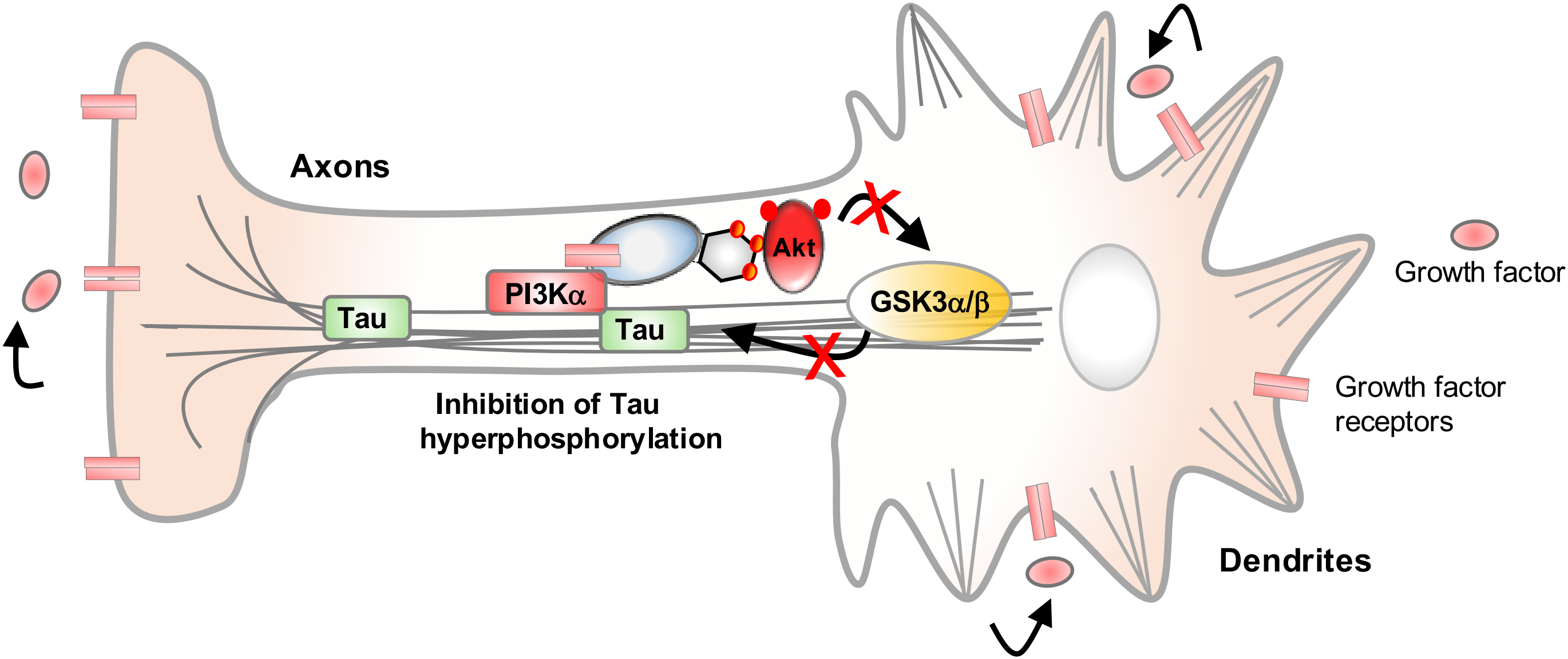
Schematic diagram showing the role of tau in regulation of PI3K/Akt survival signaling in neurons. Tau directly binds with PI3Kα, a major PI 3-kinase driving PI3K/Akt survival signaling downstream of receptor tyrosine kinases activated by different neurotrophic growth factors. PI3Kα interaction with tau facilitates PI3Kα activation at the proximity of axonal/dendritic microtubules in response to neurotrophic growth factors. Importantly, activated PI3K/Akt signaling also helps to prevent GSK3α/β-phosphorylation of tau keeping tau binding to microtubules intact.

## ACKNOWLEGMENTS

We thank members of the Anderson, Audhya and Cryns lab for suggestions and discussions. This work was supported by a National Institutes of Health grant R35GM134955 (R.A.A.), National Institutes of Health grant 5R21AG074605-02 (N. T. and R. A.A.), Department of Defense Breast Cancer Research Program grants, HT9425-23-1-0554 (R.A.A.), and HT9425-23-1-0553 (V.L.C.), and National Institutes of Health grants R01NS124165 and R35GM134865 (A.A.).

## Materials and Methods

### Antibodies and Reagents

Akt: Cell Signaling, Cat. No. 4298

Actin: Cell Signaling, Cat. No. 4967

GAPDH: Santa Cruz Biotechnologies, Cat. No. sc-47724,

pAkt: Cell Signaling, Cat. No. 9271

Tau (rabbit): Cell Signaling, Cat. No. 46687

Tubulin: Abcam, Cat. No. ab6046

PI3,4,5P_3_ (mouse): Echelon, Bioscience, Cat. No. z-P345b

Normal mouse IgG Sepharose beads: Santa Cruz Biotech.; Cat. No. sc-2343

Mouse anti-tau antibody IgG Sepharose beads: Santa Cruz Biotech., Cat. No. sc-390476

p110α: Cell Signaling, Cat. No. 4249

p110α: Abcam, Cat. No. ab40776

p85α: Abcam, Cat. No. ab191606

PI3Kα protein: Echelon Biosciences, Inc, Cat. No. E-2000

Huma tau protein: R & D system (catalog # SP-495)

siRNA for rat tau: Santa Cruz Biotech., Cat. No. sc-61900

Vincristine: Selleckchem., Cat. No. S1241

### Cell culture

Primary rat hippocampus neurons were purchased from Life Technologies Corporation (A1084101). The neurons were seeded into cover glass-coated with Poly-D-Lysine and cultured in Neurobasal Plus Medium supplemented with B-27 Plus Supplement. Neurons were allowed to grow in complete neurobasal medium, half-medium changed with fresh-medium in every other day for 2-3 weeks before fixing the cells for immunofluorescence study.

The human iPSCs (IMR90-4)-derived neurons were obtained from Dr. Audhya laboratory (University of Wisconsin-Madison) and are described previously (59).

PC12 cells were obtained from ATCC and grown in MDEM containing 10% FBS and antibiotics (penicillin/streptomycin) at 37°C and 5% CO2.

### Microscale thermophoresis (MST)

The PI3Kα holoenzyme was obtained from Echelon Bioscience, C2 domain from p110α catalytic subunit was purified as described previously (28). Human tau protein was obtained from R & D system (catalog # SP-495). The target protein labeling and MST assay were performed as described previously (28, 38).

### Proximity Ligation Assay (PLA)

After fixation and permeabilization, cells were blocked before incubation with primary antibodies overnight at 4°C followed by PLA assay as described previously (38).

### Immunoprecipitation (IP)/co-immunoprecipitation (co-IP)

Whole brain from Sprague-Dawley rat was obtained from Dr. Audhya laboratory (University of Wisconsin-Madison) and are described previously (59). The preparation of brain lysates for tau immunoprecipitation and co-immunoprecipitation of associated proteins was performed as follows:

1. Whole rat brain tissue was grinded into powder using a motor and pestle in liquid nitrogen.
2. Frozen brain power was allowed to rehydrate in lysis buffer (1:5 by volume) for 30-60 minutes at 4°C. The lysis buffer was composed of 50 mM HEPES (pH 7.4), 150 mM NaCl, 4 mM EGTA, 4 mM EDTA, 15% glycerol, 1% Triton X-100 and complete protease/phosphatase inhibitor cocktail tablet (Fisher Scientific).
3. Brain lysates were allowed to rotate for 1-2 hours at 4°C with occasional pipetting.
4. Brain lysates were centrifuged at 16,000 rpm for 30-60 minutes at 4°C.
5. The clear supernatant obtained was transferred to new tubes and pellets discarded.
6. The clear supernatant was used to immunoprecipitate tau by incubating with mouse tau antibody-coupled Sepharose beads overnight at 4°C.
7. The beads were washed with lysis buffer 3 times before eluting the proteins with 2xSDS-sample buffer.

For examination of tau co-immunoprecipitation of PI3Kα in response to insulin-stimulation in PC12 cells, the PC12 cells were grown in 10 cm culture dishes. The cells were lysed using lysis buffer as used above. The cell lysates were incubated in rotor for 2 hours at 4°C. Lysates were centrifuged 16,000 rpm for 15 minutes at 4°C. The clear cell lysates were transferred to new tubes and pellet obtained discarded. The clear lysates were used to immunoprecipitate tau followed by examination of co-immunoprecipitated proteins by immunoblotting.

### Statistics and Reproducibility

Each experiment was repeated at least three times independently. The data are presented mean ± s.d. from at least three independent experiments with similar results.

